# Olfactory epithelium infection is dispensable for SARS-CoV-2 transmission in hamster

**DOI:** 10.64898/2026.12.16.774714

**Authors:** Paul Irtelli, Juliette Jacquelin, Bernard Klonjkowski, Sophie Le Poder, Nicolas Meunier

**Author notes:** Authors contributed equally (Sophie Le Poder, Nicolas Meunier). **Author Contributions:** Conceptualization: NM; SLP; BK and PI. Investigation: PI; JJ; SLP and NM. Writing: NM; SLP; and PI, with input from all authors.

## Abstract

Respiratory virus transmission relies on several factors. Some are related to the host and notably the infected tissue serving as a reservoir for aerosol formation. Recent data indicate that the nasal cavity plays a central role for their transmission notably for influenza virus and SARS-CoV-2. However, the nasal cavity is a complex structure housing several different epithelia. SARS-CoV-2 infection is characterized with a high rate of anosmia which can be linked to its ability to infect the olfactory epithelium but this virus is also able to infect the respiratory epithelium. The respective contribution of these epithelia to respiratory virus transmission has not been explored.

Using hamster as a SARS-CoV-2 transmission model, we first explored the kinetic of early infection in the nasal cavity compared to the early shedding and transmission of the virus. At 18h post infection, the virus can be efficiently transmitted with infection mainly restricted to the respiratory epithelium, raising the question of the ability of olfactory epithelium infection to participate in virus shedding. We further found that olfactory epithelium destruction by methimazole treatment did not hamper the ability of the virus to be shed and transmitted. Thus, our results show that the infection of the olfactory epithelium may have a minor role in virus transmission.

## Introduction

Respiratory viruses are a major burden on human health. While vaccination is efficient to limit severe cases, it does not stop respiratory virus transmission [1]. Understanding transmission of respiratory viruses is critical in order to control future pandemics. In addition to host sensitivity, transmission of respiratory viruses is dependent on many different factors including the ability of the virus to bypass host primal defences such as muco-ciliary clearance, reaching infectable cells, escape host immune system to replicate efficiently, spread in the environment and keep viral particle infectivity in an aggressive environment before reaching a new host [2]. The viral tissue origin seems also essential. Indeed, the upper respiratory airways including the nasal cavity has been shown to be the main reservoir of transmission at least for influenza virus [3] and SARS-CoV-2 [4] based on ferret and hamster studies, respectively. However, the nasal cavity is a complex structure, holding different epithelia including among others respiratory (RE) and olfactory epithelium (OE), both sensitive to SARS-CoV-2 infection [5].

OE infection is a landmark of SARS-CoV-2. Indeed, no previous respiratory virus has led to so much olfactory disorders with anosmia rate higher than 50% for the first variants [6]. The impact of SARS-CoV-2 on the OE is now well characterized. The OE is mainly composed of supporting cells called sustentacular cells enwrapping olfactory neurons, both being regularly regenerated thanks to pluripotent basal cells [7]. SARS-CoV-2 infects mainly the supporting cells in the OE that express both ACE2 and TMPRSS2 which are key elements for SARS-CoV-2 entry [8]. This infection is rapidly followed by innate immune cell infiltration including neutrophils leading to OE destruction with release of cellular debris in the lumen of the nasal cavity [9]. Comparatively, the infection of the RE in the nasal cavity has been less characterized *in vivo*, but extensively *in vitro*, notably using air-liquid interface nasal epithelial cells. Such studies have shown that SARS-CoV-2 can effectively infect these cells leading to deciliation and alteration of mucociliary clearance [10].

SARS-CoV-2 transmission is very effective and can be studied in hamster [11]. It has been shown that following nasal instillation in this animal model, the virus starts to shed 16h post infection with a surprisingly early peak of transmission effectiveness at 24h [12]. On our side, we previously observed that SARS-CoV-2 infection varies in space and time in the nasal cavity with the first infected epithelium in the nose being the RE which is the main infected one at 24h post infection [9]. Astonishingly, while the virus presence increases drastically in the OE at 2dpi, the transmission rate is rather lower than at 24hpi [13]. Such discrepancy raises the question of the infected tissue related to SARS-CoV-2 transmission. In the present study, we focused on early stages of infection when the virus starts to be shed from the nasal cavity and used the classical model of OE induced destruction by methimazole to decipher OE infection contribution in SARS-CoV-2 transmission.

## Materials and Methods

### Virus

All experiments were carried out with the SARS-CoV-2 D614G strain BetaCoV/France/IDF/200107/2020, an early European isolate from March 2020 recovered by Dr. Paccoud at the La Pitié-Salpêtrière Hospital (Paris, France). The strain was kindly supplied by the Urgent Response to Biological Threats unit (CIBU) of Institut Pasteur (Paris, France), headed by Dr. Jean-Claude Manuguerra, and amplified on Vero E6 cells.

### Animals

Eight-week-old male Syrian hamsters were purchased from Janvier’s breeding center (Le Genest-Saint-Isle, France). Animal experiments were carried out in the animal biosafety level 3 facility of the UMR Virologie (ENVA, Maisons-Alfort), approved by the ANSES/EnvA/UPEC Ethics Committee CE2A16 and authorized by the French Ministry of Research (APAFIS #48486-2024032023354002 v5).

Six animals served as controls (Non-Infected, NI) and 18 as sentinels for inter-host transmission experiments. Thirty animals were infected by nasal instillation of 5 × 10³ TCID₅₀ of the D614G strain in 80 µL of Dulbecco’s Modified Eagle Medium (DMEM) under isoflurane anesthesia, as previously described [14].

Methimazole was used to chemically ablate the OE [15] in order to evaluate its role in airborne transmission. Seven days prior to infection, 12 hamsters received a single intraperitoneal injection of either methimazole (50mg/kg; n = 6) or 200µL of PBS alone (n = 6).

To evaluate SARS-CoV-2 infection in the nasal cavity, groups of 6 hamsters were euthanized at 18, 24 and 48 hpi. To evaluate viral transmission all sentinel animals were euthanized 2 days after contact.

After euthanasia, the head was divided sagittaly into two halves. From one half, the respiratory turbinates, olfactory turbinates or Steno’s gland were harvested for RNA extraction and RT-qPCR analysis. The other hemi-head was used for immunohistochemistry.

### Behavior experiments

We evaluated the hamster sense of smell thanks to the buried food test [16] just before methimazole treatment and at 3 and 6 days post-treatment. Hamsters were first familiarized with the test cage filled with 5 cm of bedding (one 5 min session) as well as with the food by leaving several small pieces of it in their home cage overnight. After verifying that each animal was acclimated to the test conditions, we recorded their ability to find a piece of cheese (10 × 4 × 2 mm of Emmental) buried less than 1 cm deep. During the test, we verified that the hamsters were actively foraging.

### Viral titration of nasal swabs

Nasal swabs were collected at different time points after infection (**Fig. 1A**) to measure the secreted viral load. They were immersed in 400 µL of DMEM supplemented with 1% sodium pyruvate and penicillin–streptomycin antibiotics, and immediately stored at −80 °C until titration by 50% tissue culture infectious dose (TCID₅₀) assay on Vero E6 cells, as described previously [17]. Briefly, each nasal swab was serially diluted in DMEM containing 1% sodium pyruvate and 1% antibiotics. Samples collected up to 20 hpi were initially diluted 1:5 and then underwent six successive 1:5 dilutions, whereas samples collected at later time points were initially diluted 1:10, followed by six successive 1:5 dilutions. After 2 h of incubation at 37 °C with trypsin, the medium was supplemented with 5% fetal calf serum (FCS), and viral cytopathic effects were scored 5 days later using an all-or-nothing method. Infectious titers were expressed as TCID₅₀/mL according to the Spearman–Kärber method [18].

**Figure 1:**
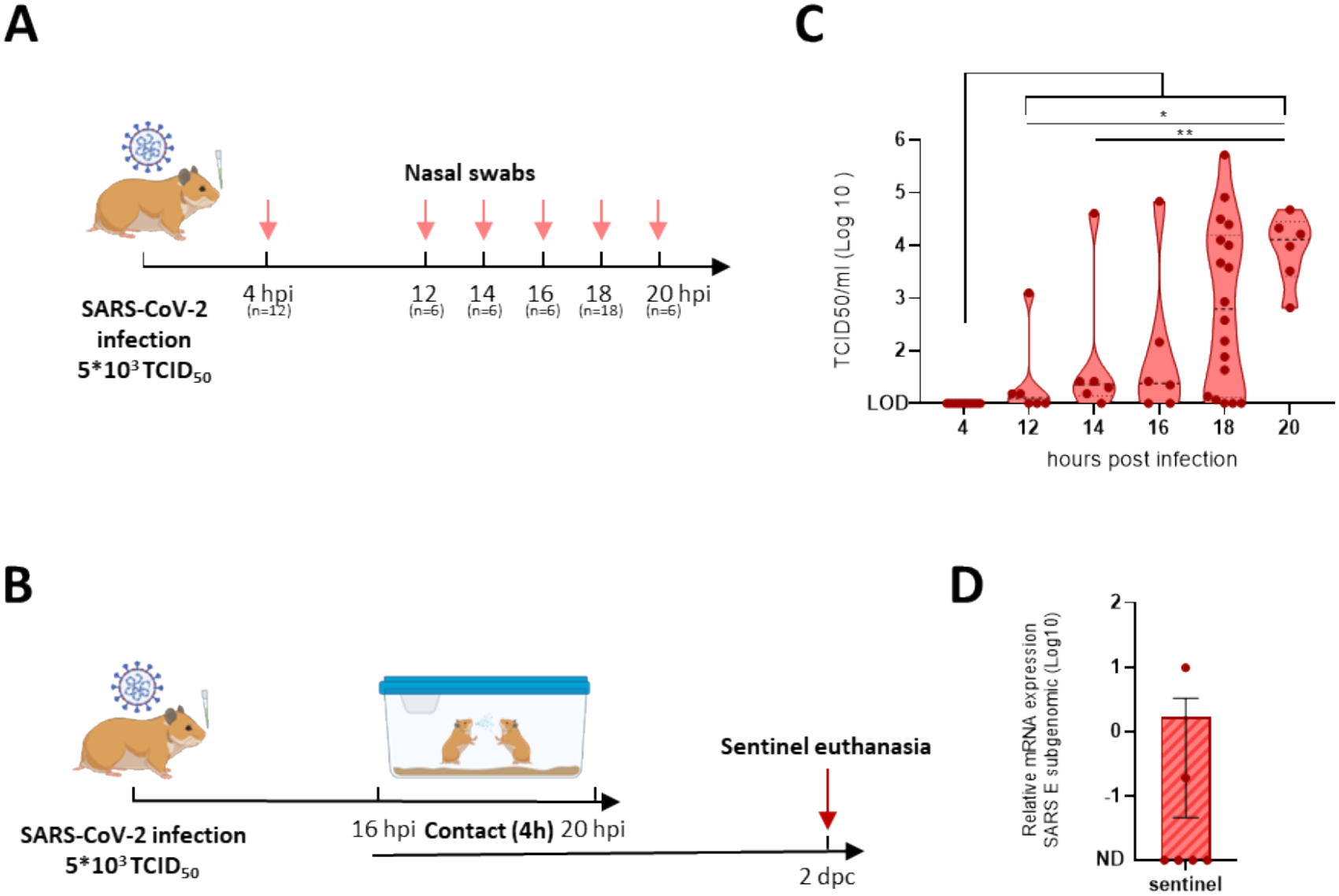
Inter-host transmission of SARS-CoV-2 starts between 16 and 20 hpi. (**A, B**) Experimental design (**C**) Infectious viral particles in nasal swabs collected from 4 to 20 hpi in infected hamsters and (**D**) Viral replication in the respiratory epithelium of sentinel hamsters 2 days post contact, assessed by RT-qPCR targeting SARS-CoV-2 E subgenomic RNA. Mean ±SEM, Mann–Whitney; *p < 0.05; **p < 0.01.

### RNA extraction and RT-qPCR analysis

Total RNA was extracted from frozen tissues using the TRIzol/chloroform method [19]. RNA (400 ng) was reverse-transcribed using the SuperScript™ IV First-Strand Synthesis System (Invitrogen) according to the manufacturer’s instructions. The resulting cDNA was quantified using a NanoDrop OneC spectrophotometer (Thermo Scientific), diluted to 100 ng/µL and stored at −20 °C. Viral RNA and host gene transcripts were quantified by real-time PCR using the QuantiNOVA SYBR® Green PCR Kit (Qiagen) in 20 µL reactions containing 200 ng of cDNA following the supplier’s protocols. Expression levels were calculated with the comparative Ct (2^−ΔCt^) method and normalized to the mean of two reference genes, beta-actin and DICER, chosen for their stable expression across samples. All primers are listed in **Supplementary Table 1**.

### Immunohistochemistry and quantifications

Immunohistochemistry on nasal cavity tissue sections was performed as described previously [14]. Hemi-heads were fixed in 4% paraformaldehyde (PFA) for 3 days at room temperature, decalcified in Osteosoft (101728; Merck Millipore, France) for 3 weeks and cryoprotected in 30% sucrose. Coronal cryosections (12 µm) of the nasal cavity were then prepared and stored at −80 °C until use.

For immunohistochemistry, non-specific binding was blocked with 2% bovine serum albumin (BSA) and 0.1% Triton X-100. Sections were incubated overnight with primary antibodies directed against SARS-CoV-2 N protein (1/1000; mouse monoclonal; clone ZMS1075; Sigma-Aldrich), ionized calcium-binding adapter molecule 1 (Iba1) (1/500; rabbit monoclonal; clone EPR16588; Abcam), macrosialin (CD68) (1/200; rabbit polyclonal; clone PA1518; Boster), myeloperoxidase (MPO) (1/1000; rabbit monoclonal EPR20257; clone ab208670; Abcam) and olfactory marker protein (OMP) (1/1000; goat polyclonal; clone 544–10001; Wako). Fluorescent detection was performed using Alexa Fluor 555 donkey anti-mouse IgG (H+L) (A31570; 1/800; Invitrogen), Alexa Fluor 488 goat anti-rabbit IgG (H+L) (A11008; 1/800; Invitrogen) and Alexa Fluor 647 Donkey anti-Goat IgG (H+L) (A-21447; 1/800; Invitrogen).

To assess early SARS-CoV-2 infection, innate immune cell infiltration and the impact of methimazole treatment, we focused our measurements on two sections of the nasal cavity. One was located in the anterior part of the nasal cavity, containing the vomeronasal organ and mainly RE, together with a small dorsal part with OE (**Fig. 2**). The other section was located in the posterior part of the nasal cavity, containing mainly OE and Steno’s gland.

**Figure 2:**
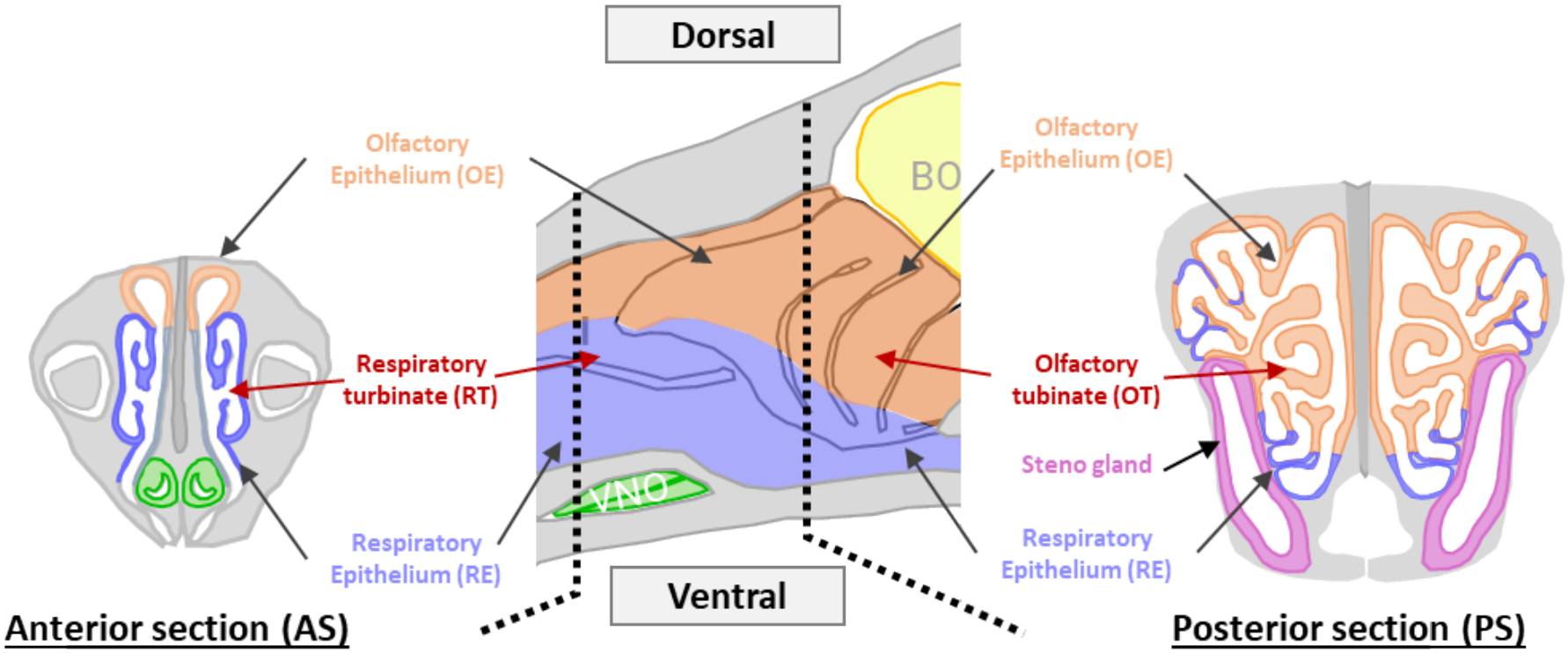
Anatomy of the hamster nasal cavity. Distribution of the respiratory and olfactory epithelia, and localization of the anterior and posterior coronal sections used for histology

SARS-CoV-2 N protein, Iba1, CD68, MPO and OMP stainings were studied in the epithelia, in order to determine, respectively, the extent of SARS-CoV-2 infection, the infiltration level of resident or circulating macrophages and neutrophils related to inflammation and the integrity of mature OSNs. Two complementary approaches were used for quantification: measurement of the stained area with ImageJ (Rasband, W.S., NIH, USA) for the SARS-CoV-2 N protein [20, 21], and quantitative scoring of immune cell infiltration for Iba1, CD68 and MPO [14].

Infection was quantified in the RE, OE and Steno’s gland by measuring the stained area after applying the same threshold across all images using ImageJ (Rasband, W.S., NIH, USA). Immune cell infiltration was evaluated by two investigators on three slides per animal, using scoring of Iba1⁺, CD68⁺ and MPO⁺ cells presence (for respectively resident or circulating macrophages and neutrophils) on a scale from 0 (absence) to 10 (fully infiltrated). For Iba1⁺ cells, a score of 1 corresponded to the basal presence of resident macrophages observed in non-infected animals. In the methimazole experiment, the thickness of the septal OE in the posterior section of the nasal cavity was measured with ImageJ on DAPI-stained sections. For each animal, four measurements, taken from the top to the middle part of the septum in a posterior section, were made and averaged to determine the OE thickness.

Images for all fluorescent IHC were acquired using an evident IX83 inverted microscope equipped with a Hamamatsu ORCA Fusion camera. All quantifications were performed blindly of the treatment.

### Statistical analysis

All analyses were performed with Prism 9.0.1 (GraphPad). Groups were compared using the nonparametric Mann–Whitney test, and error bars indicate the SEM. Sample sizes, statistical tests and p values are provided in the figure legends.

## Results

### Virus shedding and early transmission of SARS-CoV-2

In order to measure the start of virus shedding following infection by nasal instillation, we collected regularly nasal swabs from 4 hpi to 20 hpi (**Fig. 1A**). The virus was not detectable at 4 hpi excluding detection of the inoculated virus at this stage (**Fig. 1B**). It appears at 12 hpi and reaches similar levels at 20hpi than that we previously observed at 24 hpi (~10^4^ TCID_50_/mL [13]). Consistent with previous experiments [12], a 4h contact centred around 18hpi was sufficient to transmit the virus for 2 of the 6 sentinels (**Fig. 1C and Supp Fig. 1**).

### Early molecular impact on OE and RE genes expression following SARS-CoV-2 infection

As we previously observed that the RE is more infected in early stages than the OE, we decided to measure separately the evolution of genes expression in the respiratory and olfactory turbinates (containing mainly RE and OE respectively, **Fig. 2**).

We first investigate the viral presence and IFN-λ3 activation in RT and OT at 18hpi in comparison with later stage of infection (24h and 48hpi, **Fig. 3**). Viral subgenomic RNA was detected in all animals from 18hpi in both tissues although with greater inter-animal variability in the OT. IFN-λ3 expression was activated in only a few animals, and was concomitant with *Mx2* overexpression, regardless of the epithelium studied. At later stages of infection, viral loads significantly increased in both epithelia, concomitantly with clear activation of IFN-λ3. In a second step, we assessed the activation of genes involved in the early innate antiviral response, upstream of interferon production (TLR3, IRF3 and IRF7). All these genes are upregulated from 18hpi in the RT but only TLR3 in OT. Taken together these results indicate an infection of the RT before OT concomitant with a preliminary start of IFN-λ3 production at 18 hpi.

**Figure 3:**
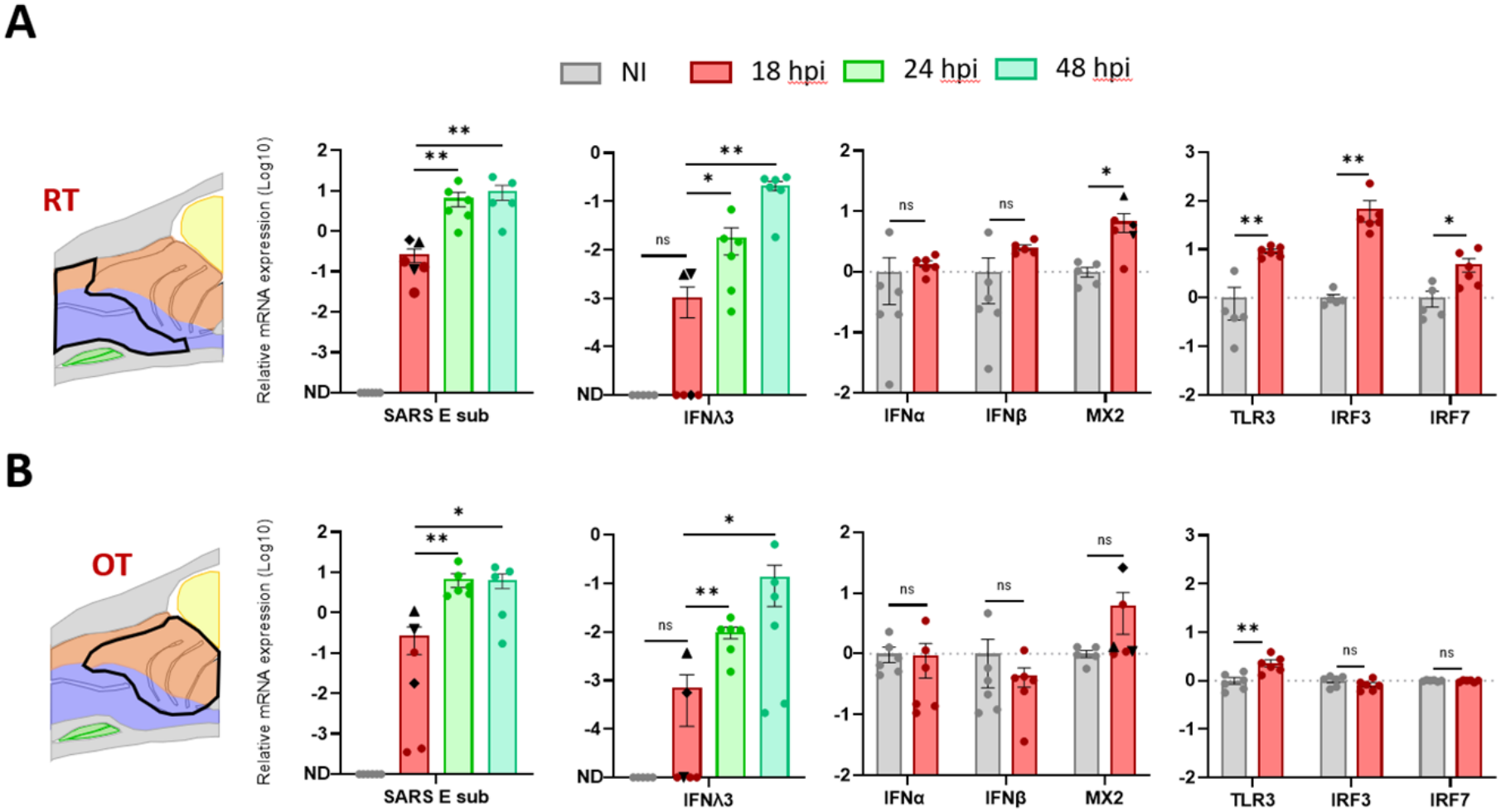
Early innate immune response in the olfactory and respiratory turbinates. mRNA relative expression of SARS-CoV-2 E subgenomic RNA and IFN-λ3 in non-infected (NI) hamsters and at 18, 24 and 48 hpi, and of IFN-α, IFN-β, TLR3, IRF3, IRF7 and MX2 in NI hamsters and at 18 hpi, (**A**) in the respiratory turbinate (RT) and (**B**) the olfactory turbinate (OT). Animals positive for IFN-λ3 expression are highlighted with specific symbols for MX2 and viral mRNA expressions. Means ± SEM, n = 6, Mann Whitney; *p < 0.05; **p < 0.01; ns: p > 0.05.

### Epithelium infection and innate immune cell presence at 18 hpi

We examined by immunohistochemistry the presence of the virus in the different epithelium on two separated sections containing mainly RE (Anterior section) or OE (Posterior section) and compared 18 hpi vs 24 hpi (**Fig. 4A**). Consistent with infection level at 24 hpi, the RE was more infected than the OE in both sections and both time but while the OE starts to be infected at 24 hpi, it was barely the case at 18 hpi (**Fig. 4B**). We also observed that the epithelium laying the Steno’s gland was also already infected at 18hpi (**Supp. Fig. 2**). We next examined if at this early stage of infection, we could observe innate immune cell infiltration. Iba1^+^ resident macrophages were indeed more present notably in a small area of the RE in the centre of the anterior section (**Fig. 5A**) compared to non-infected animals. We previously observed that along Iba1^+^ cell infiltration, CD68^+^ circulating macrophages and MPO^+^ neutrophils [9] appear in the infected epithelium. We observed a significant increase of CD68^+^ cells but not of MPO^+^ neutrophils (**Fig. 5B**).

**Figure 4:**
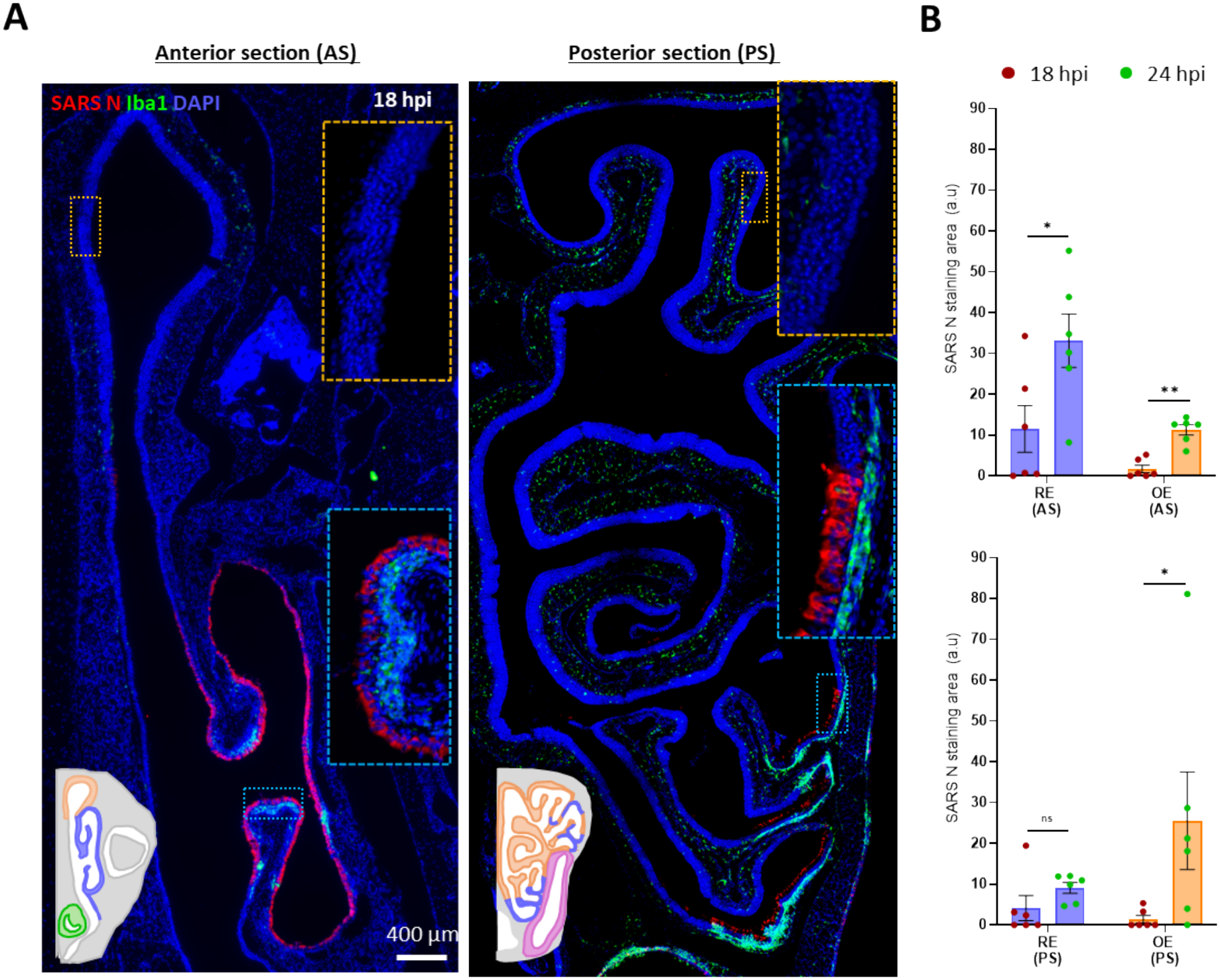
SARS-CoV-2 infection is mainly restricted to the respiratory epithelium at 18 hpi. (**A**) Representative images of SARS-CoV-2 infection in the anterior section (left) and the posterior section (right) at 18 hpi, with higher magnification of the olfactory (orange dashed line) and respiratory (blue dashed line) epithelium in the insets. (**B**) SARS-CoV-2 N-stained area at 18 and 24 hpi in the respiratory (RE) and olfactory (OE) epithelium of the anterior section (AS) and in the OE of the posterior section (PS). Means ± SEM, n = 6, Mann Whitney; *p < 0.05; **p < 0.01.

**Figure 5:**
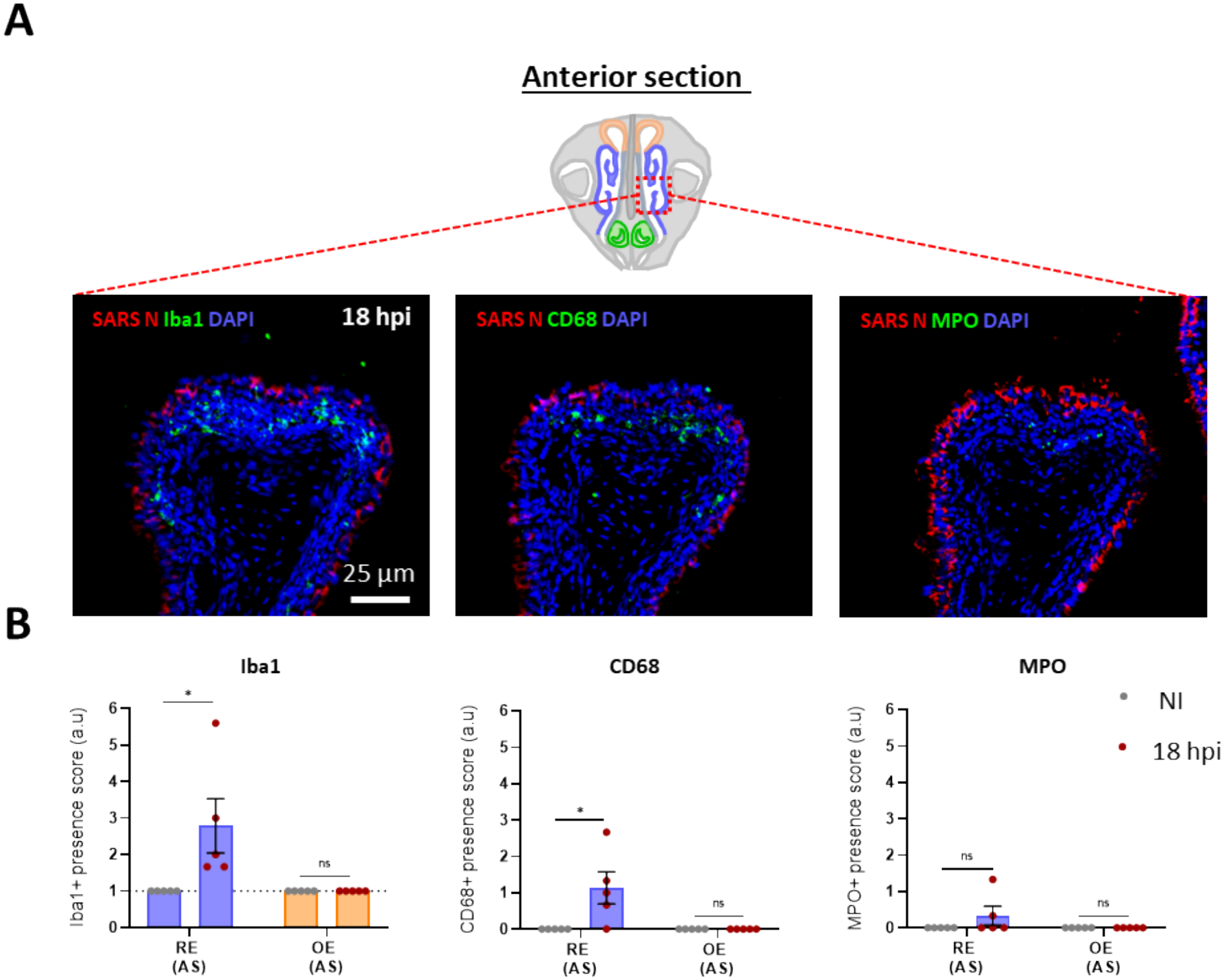
SARS-CoV-2 infection of the respiratory epithelium is associated with an early resident macrophage infiltration. (**A**) Representative images of resident macrophage (Iba1), circulating macrophage (CD68) and neutrophil (MPO) infiltration in the respiratory epithelium at 18 hpi in successive slices of the same animal (**B**) Presence of Iba1⁺, CD68⁺ and MPO⁺ cell infiltration in the respiratory (RE) and olfactory (OE) epithelium of the anterior section in non-infected (NI) hamsters and at 18 hpi. Mean scores ± SEM, n = 6, Mann Whitney; *p < 0.05; ns: p > 0.05.

### Virus shedding and transmission in methimazole treated hamster inducing OE destruction

The fact that SARS-CoV-2 infects mainly the RE in the early stages along most of the transmission occurring around 24h rise the question of the importance of the OE in virus shedding. Methimazole treatment has been used in olfactory research since the 90s to induce OE destruction [22]. We thus thought to follow SARS-CoV-2 transmission from infection of methimazole treated hamsters. Such treatment has been shown to be inflammatory in hamsters [23] as neutrophils presence is increased in the nasal cavity for one week. In order to limit the impact of neutrophil presence during SARS-CoV-2 infection, we infected a group of hamsters 7 days after methimazole treatment (**Fig. 6A**). We verified the effectiveness of methimazole treatment by evaluating the hamster sense of smell. At 3 days post treatment, all hamsters failed the buried food test and only 2 of them started to recover at 6 days post treatment (**Fig. 6B**). We verified also that OMP presence (marker of mature olfactory neurons; **Fig. 6C, D**) as well as thickness of the OE in the septum (**Fig. 6E**) were decreased confirming the impact of the treatment on the OE.

**Figure 6:**
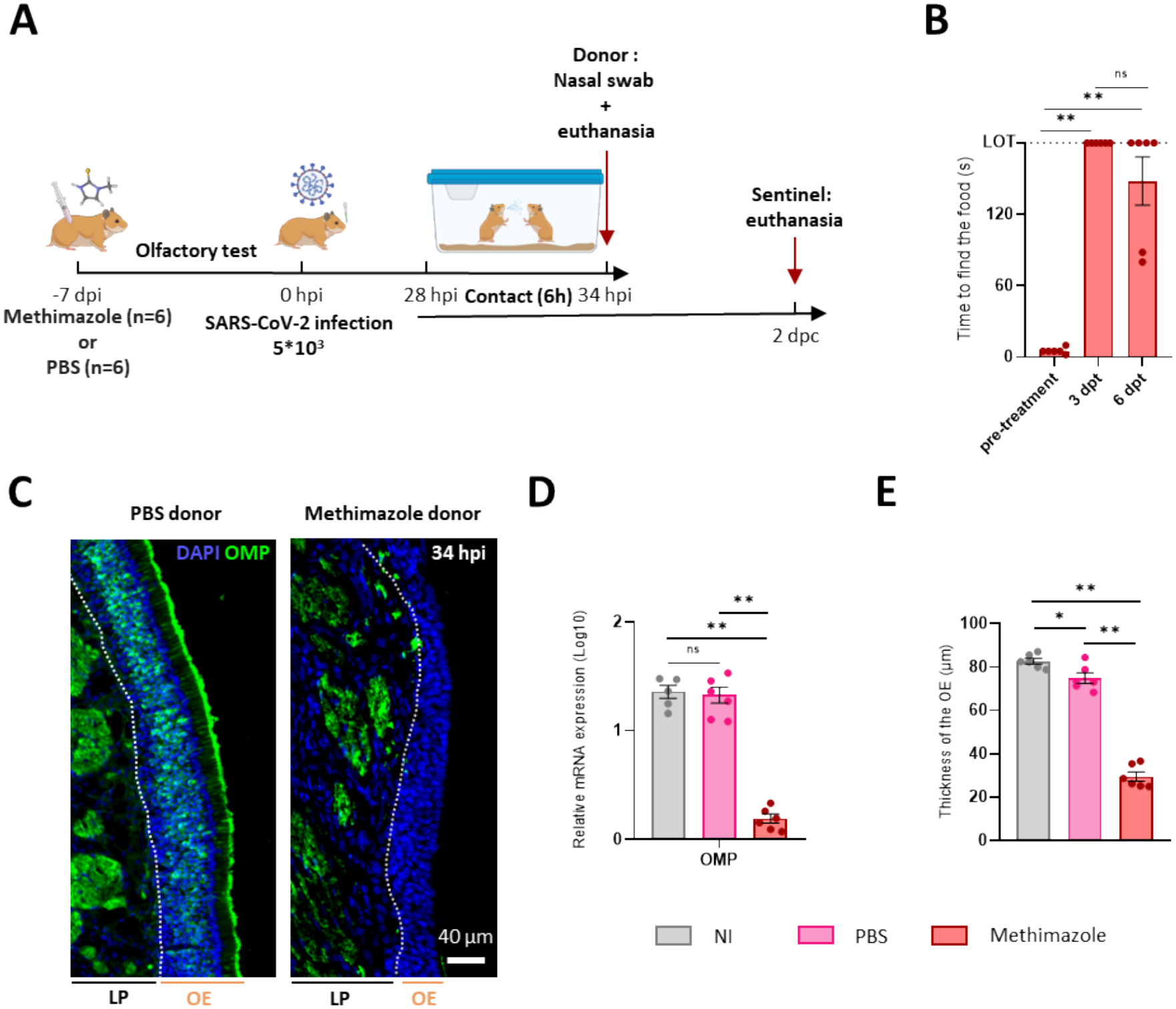
Validation of methimazole treatment in hamster to induce olfactory epithelium destruction. (**A**) Experimental design. (**B**) Time to find the buried food before and after methimazole treatment, with a limit of time (LOT) of 180 s. (**C**) Representative images of OMP staining (The separation of the lamina propria (LP) is indicated by a dashed line) (**D**) OMP mRNA relative expression in non-infected (NI), PBS and methimazole treated hamsters. (**E**) Thickness of the olfactory epithelium (OE) in the septum of the posterior region. Means ± SEM, n = 6, Mann Whitney; *p < 0.05; **p < 0.01; ns: p > 0.05.

Following infection of methimazole treated hamster by SARS-CoV-2, we confirmed by immunohistochemistry that the SARS-CoV-2 infection led to presence of the virus in the RE but not in the OE (**Fig. 7A**). The OE destruction did not impact the virus shedding measured through viral quantification in nasal swabs (**Fig. 7B**) and transmission to sentinels was as effective as in non-treated animals (Similar level of subgenomic viral mRNA in sentinels in contact with methimazole or PBS treated infected hamsters, **Fig. 7C**).

**Figure 7:**
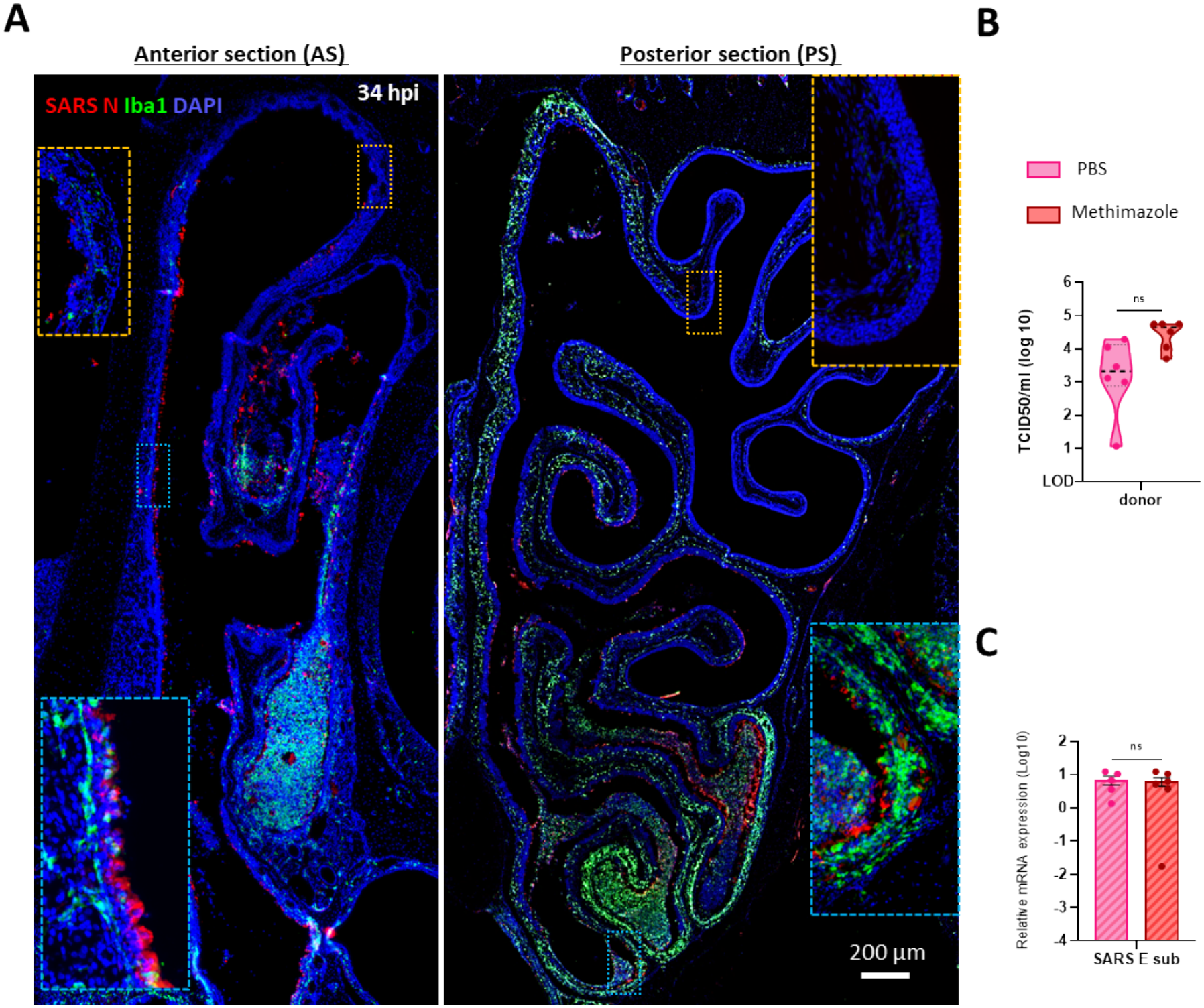
SARS-CoV-2 shedding and inter-host transmission are maintained despite the loss of olfactory epithelium. (**A**) Representative images of SARS-CoV-2 infection and Iba1^+^ resident macrophages infiltration in the anterior and posterior sections of the nasal cavity of a methimazole treated donor. (**B**) Infectious viral titres in nasal swabs of PBS or methimazole treated hamsters at 34 hpi (**C**) Subgenomic RNA level in respiratory turbinates of sentinels in contact with PBS or methimazole treated hamsters at 2 days post contact. Means ± SEM, n = 6, Mann Whitney; ns: p>0.05.

## Discussion

The COVID-19 pandemic has highlighted the lack of knowledge about respiratory virus transmission at that time. Indeed, the airborne transmission as the main route for SARS-CoV-2 has been recognized by the World Health Organization (WHO) with delay leading to cleaning surfaces rather than wearing mask as early protective measures [24]. This transmission is now better understood [2] pointing notably an important role for the upper respiratory tract as a reservoir [4, 5]. The nasal cavity seems to play a predominant role as being the first structure infected but so far very view studies have explored the importance of the infected cell nature for effective transmission. One limitation is that most studies focus on olfactory turbinate epithelium containing mainly OE. To our knowledge, we present here the first data presenting side by side respiratory and olfactory turbinate gene expression impact by SARS-CoV-2 infection. Such approach allowed us to confirm that genes expression modulation in these structures are consistent with the histological data showing an early impact of infection in the RE where we observe early interferon related genes modulation in the respiratory turbinates (**Fig. 3**).

SARS-CoV-2 infection in the nasal cavity has been focused on the OE mainly related to a high level of anosmia [6]. In the OE, sustentacular cells are the main infected cell type related to the high expression of ACE2 and TMPRSS2 that are key entry factors for early variants [8, 25]. However, SARS-CoV-2 can also infect bowman’s gland cells as well as the respiratory epithelium [26]. Such pleiotropic ability raises the question of the importance of cell type infection for virus transmission. We show here that early transmission of SARS-CoV-2 around 18 hpi is concomitant with infection restricted to the respiratory epithelium (**Fig. 4B**). Interestingly at such early steps, the induction of innate immune responses, including type I and III interferons (**Fig. 3**), was only weakly activated. This is consistent with *in vitro* studies showing that a clear interferon response is induced only from 24 hpi onwards. This delayed kinetics is a hallmark of SARS-CoV-2 infection, as influenza viruses induce interferon production earlier and more rapidly after the onset of viral replication [27]. Nevertheless, immune cell infiltration already starts at 18 hpi and we observed that Iba1^+^ resident macrophages seem to be the first recruited cells in the vicinity of infected cells before arrival of CD68^+^ circulating macrophages and MPO^+^ neutrophils (**Fig. 5**). Hamsters deprived of OE after methimazole treatment can still be infected by SARS-CoV-2 and in such condition, the virus transmission is not impaired (**Fig.7**) showing that the OE infection is not necessary for virus shedding and effective transmission of SARS-CoV-2. Such result is counterintuitive as starting from 24 hpi, the majority of the infected epithelium is the OE in non-treated animal (**Fig. 4B**) and this ratio will be even higher at 34 hpi when we compared with methimazole treated animal. Such result is however consistent with the discrepancy between area of OE infected and virus shedding. Indeed, SARS-CoV-2 transmission rate and shedding start to decrease at 48 hpi [12], while the virus presence has spread to most of the OE leading to a greater surface of infected epithelium surface than at 24 hpi [28]. Overall, these results indicate that infection of the OE does not have a major contribution to virus transmission effectiveness and that other tissue including the RE are major contributor in the virus shedding.

Several hypotheses may explain such surprising results. It may be that sustentacular cells are less productive than respiratory cells during SARS-CoV-2 infection leading to less shedding from the infected OE. ScRNA-seq analysis revealed that multiple cell types within the respiratory epithelium can be infected by SARS-CoV-2, although ciliated cells appear to be among the most productive [27]. It would be of interest to compare the viral subgenomic RNA level in sustentacular vs respiratory cell during infection. It may also be that the virus shedding may benefit from mucociliary clearance which is mostly absent in the OE as it lacks any mobile cilia [29]. Finally, the immune system in the OE has been shown to be different from the RE when facing respiratory virus infection [30] notably by the existence of a blood olfactory barrier [31].

The fact that the infection in the OE has a limited contribution to virus transmission may explain the evolution of Omicron cellular tropism which is decreased for the OE [32, 33] related to its changed dependence toward TMPRSS2 for cell entry [34]. If these results can be translated to other respiratory virus infection in the nasal cavity, it raises the question of OE infection for virus transmission fitness [35]. So far, very few respiratory virus tropisms have been extensively studied in the nasal cavity. Ferret is a very good model to study influenza virus transmission. While both nasal epithelia are infected, the infection is mainly present in the RE that may be mainly responsible for transmission in this model [3]. Similar experiments could be conducted to decipher if OE infection is also dispensable for influenza virus transmission in ferret. In mice, sendaï, influenza and respiratory syncytial virus have been shown to infect mainly the OE [36, 37, 19] but mice may only transmit the sendaï virus. Studying the physiopathology of respiratory virus in their natural host may greatly improve our knowledge of the link between their cellular tropism and their transmissibility.

## Acknowledgements

We would like to thank all members of our laboratories for helpful discussion and Quentin Nevers for his help improving the manuscript.

---

**Supplementary Figure 1:**
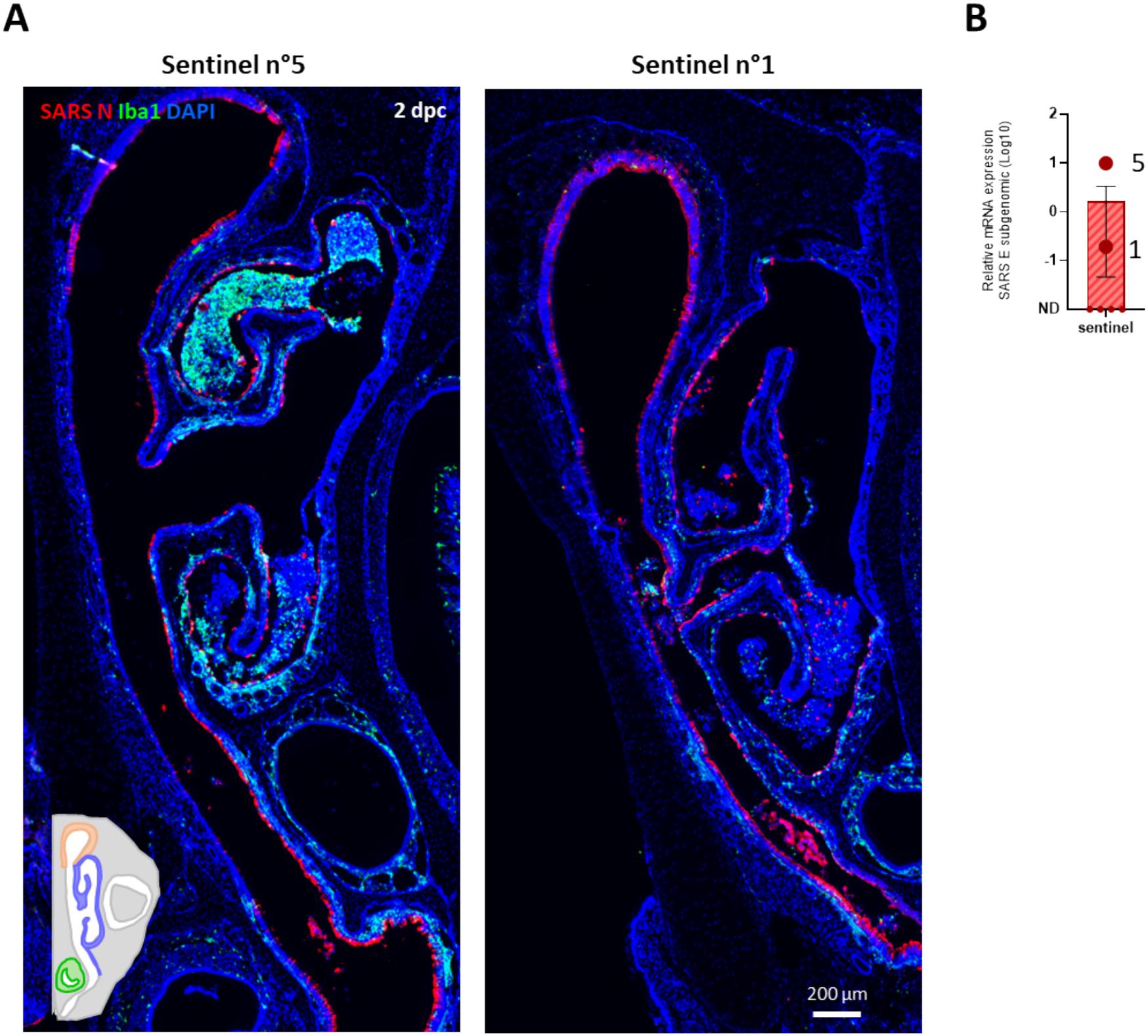
Validation of SARS-CoV-2 transmission during a 4h centred around 18 hours post infection. Representative images of SARS-CoV-2 infection in the nasal cavity of the two RT-qPCR positive sentinels from Figure 1D (2 days post contact (dpc)).

**Supplementary Figure 2:**
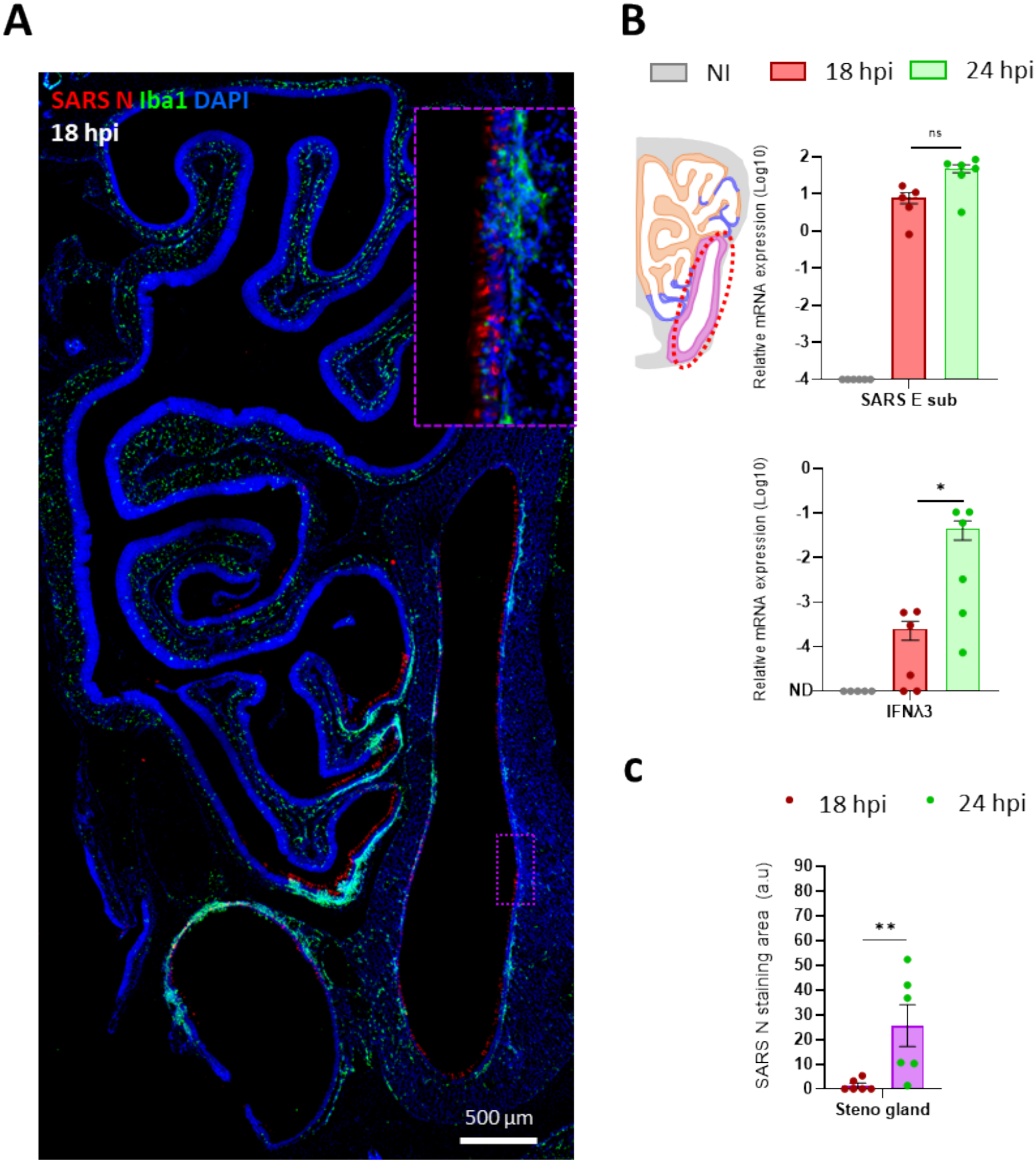
Steno’s gland is infected early by SARS-CoV-2. (**A**) SARS-CoV-2 infection in Steno’s gland at 18 hpi, with higher magnification in the inset. (**B**) mRNA relative expression of SARS-CoV-2 E subgenomic RNA and IFN-λ3 in Steno’s gland of non-infected (NI) hamsters and at 18 and 24 hpi. (**C**) SARS-CoV-2 N-stained area in Steno’s gland at 18 and 24 hpi. (Means ± SEM, n = 6, Mann Whitney; *p < 0.05; **p < 0.01; ns: p > 0.05)

**Supplementary table 1:**
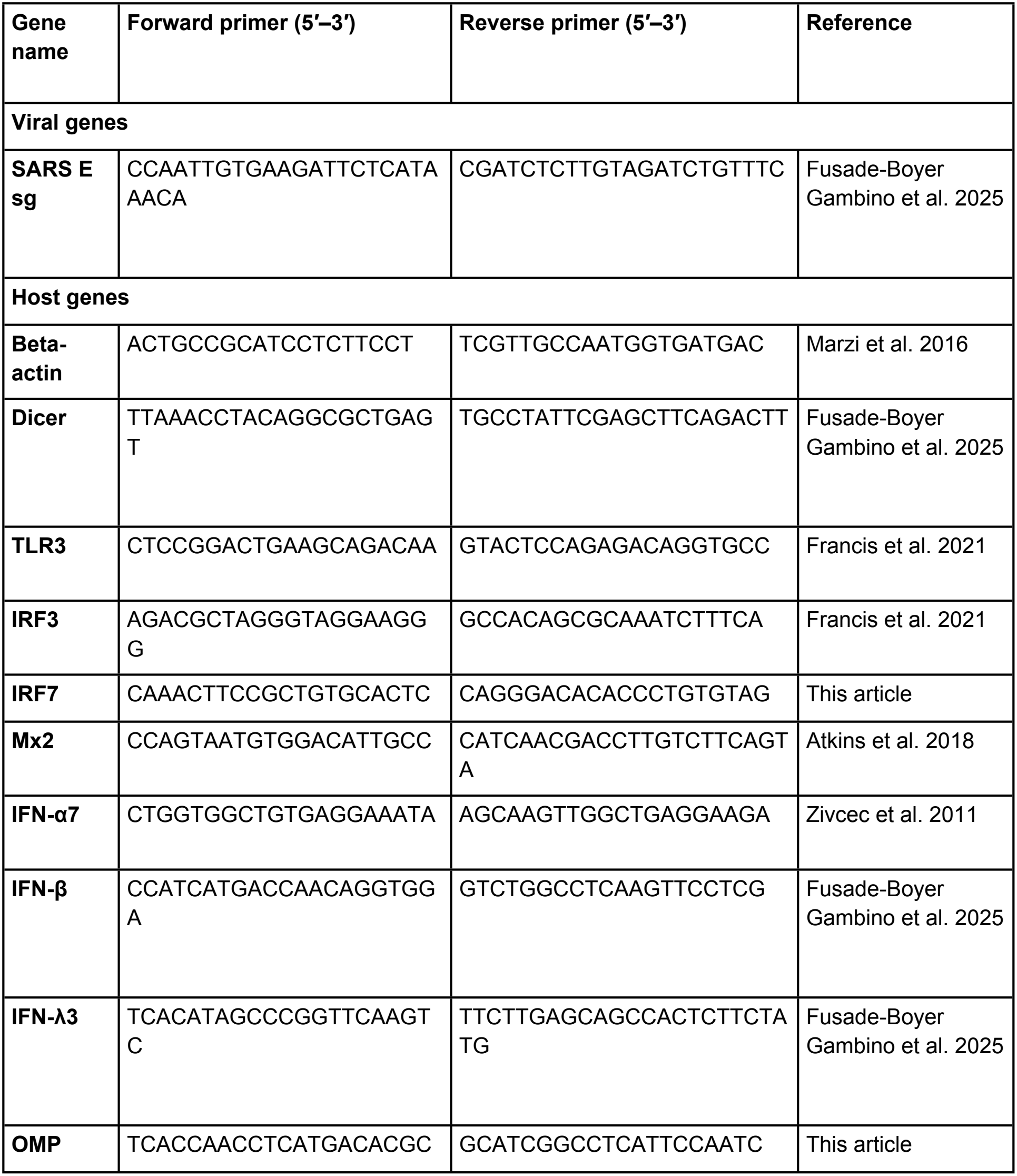
RT-qPCR primers.

